# Enhanced outcome-driven bias is a cross-species computational phenotype of autism

**DOI:** 10.64898/2026.12.19.775512

**Authors:** Aviel Sulem, Benedikt Praegel, Jaroslav Slobodskoy-Plusnin, Nathaniel J. Zuk, Yonatan Loewenstein, Adi Mizrahi, Merav Ahissar

## Abstract

Autism encompasses diverse perceptual, cognitive and social differences whose relationship remains unclear. Observations in social and moral settings led us to ask whether heightened reliance on outcomes reflects a basic principle of decision-making in autism. We tested for this tendency in a two-tone pitch discrimination task with explicit feedback in 124 adults (53 autistic and 71 neurotypical). Feedback indicated whether a response was correct but gave no information about which response would be correct on the next trial. Despite similar overall accuracy, autistic participants showed a larger difference than neurotypical participants in the probability of repeating a response after success versus failure. To test whether this pattern extends across species, we used an auditory Go/No-Go discrimination task in a genetic mouse model of autism (16p11.2 deletion). Deletion mice showed a larger difference than their wild-type littermates in the probability of licking again after success versus failure. Previous outcomes influenced behavior in both autistic participants and deletion mice, even on trials with strong sensory evidence. These findings support enhanced outcome dependence as a cross-species computational phenotype of autism. Integrating these results with earlier evidence that recent perceptual experience carries less weight in autism, we propose a different balance in decision-making, with greater weight on the consequences of previous actions.

## Introduction

Our perception and behavior rely on internal representations of the world that are continuously updated based on recent experience. Influential accounts of autism have proposed reduced influence of prior expectations on perception (Pellicano and Burr, 2012). More specifically, several findings suggest that the dynamics of updating differ in autism (Millin et al., 2018). Autistic individuals show reduced influence of recent perceptual history (Lieder et al., 2019), and slower adjustment to changes in external regularities in sensorimotor behavior (Vishne et al., 2021; Kasten et al., 2023). Consistently, reduced behavioral flexibility in adapting to changing contexts, crucial for but not unique to social interactions, has been reported in autistic individuals (van de Cruys et al., 2014; Sapey-Triomphe et al., 2022) and mouse models of autism (Noel et al., 2025). Autistic individuals also appear less susceptible to several cognitive biases (De Martino et al., 2008; Morsanyi et al., 2010; Farmer et al., 2017), a pattern that has been interpreted as enhanced rationality (Rozenkrantz et al., 2021).

We propose that this diverse set of observations may be understood in terms of the dynamics by which different sources of information update mental representations, rather than as a general reduction in updating or bias. Recent information about the statistics of the environment may exert less influence, whereas experienced outcomes may exert greater influence on subsequent behavior. Observations consistent with enhanced reliance on outcomes have been reported across ages and in very different situations in autism. For example, when an enjoyable interaction, such as a bubble-play activity used in clinical assessment, is suddenly interrupted (Luyster et al., 2009), autistic children may repeat actions that previously produced the desired outcome, including directly moving the examiner’s hand to resume the activity (Gómez, 2015). By contrast, non-autistic children are more likely to seek cues about the examiner’s intentions. A seemingly unrelated observation has been reported in more complex situations, where autistic adults are asked to make moral judgments. When a good intention accidentally leads to a harmful outcome, autistic adults give less weight to the actor’s intention and greater weight to the resulting outcome (Moran et al., 2011). Both observations suggest greater weighting of observable outcomes relative to inferred internal states, consistent with autism-associated difficulties in inferring other people’s knowledge, beliefs and intentions (Theory of Mind (Baron-Cohen et al., 1985; Frith and Frith, 2003, 2005)).

We therefore asked whether enhanced outcome bias is a general feature of decision-making in autism, expressed even in a simple perceptual task (pitch discrimination), and whether a similar enhancement is present in a mouse model of autism (16p11.2 deletion mice). In sequential decisions, outcome-driven bias is expressed as an increased tendency to repeat a response after a successful outcome and switch after an unsuccessful one (Thorndike, 1898; Abrahamyan et al., 2016). We administered auditory discrimination tasks in which successive trials were independent, such that the outcome of one trial provided no statistical information about the correct response on the next. The specific protocols differed across species to accommodate species-specific behavioral tendencies. Yet, autistic participants and 16p11.2 deletion mice both showed enhanced outcome-driven bias, suggesting that increased influence of recent outcomes may reflect a basic decision process altered in autism and in autism-associated genetic variation.

## Results

### Enhanced outcome bias in autistic adults

We first asked whether enhanced outcome-driven bias is expressed in autistic humans performing a two-tone pitch-discrimination task. On each trial, participants judged which of two serially presented tones had the higher pitch (Fig. 1A,B). We recruited two large groups of participants–71 neurotypicals and 53 autistics–matched for age, gender, and general cognitive skills (see Methods), who had similar accuracy in task performance (neurotypicals 73.5±0.9%; autistics 72.4±1.5%; Wilcoxon rank-sum, p=0.48; Fig. 1C), and similar psychometric slopes (frequency × group interaction, p=0.35; likelihood-ratio comparison of models with common versus group-specific slopes, p=0.36; Fig. 1D).

**Figure 1:**
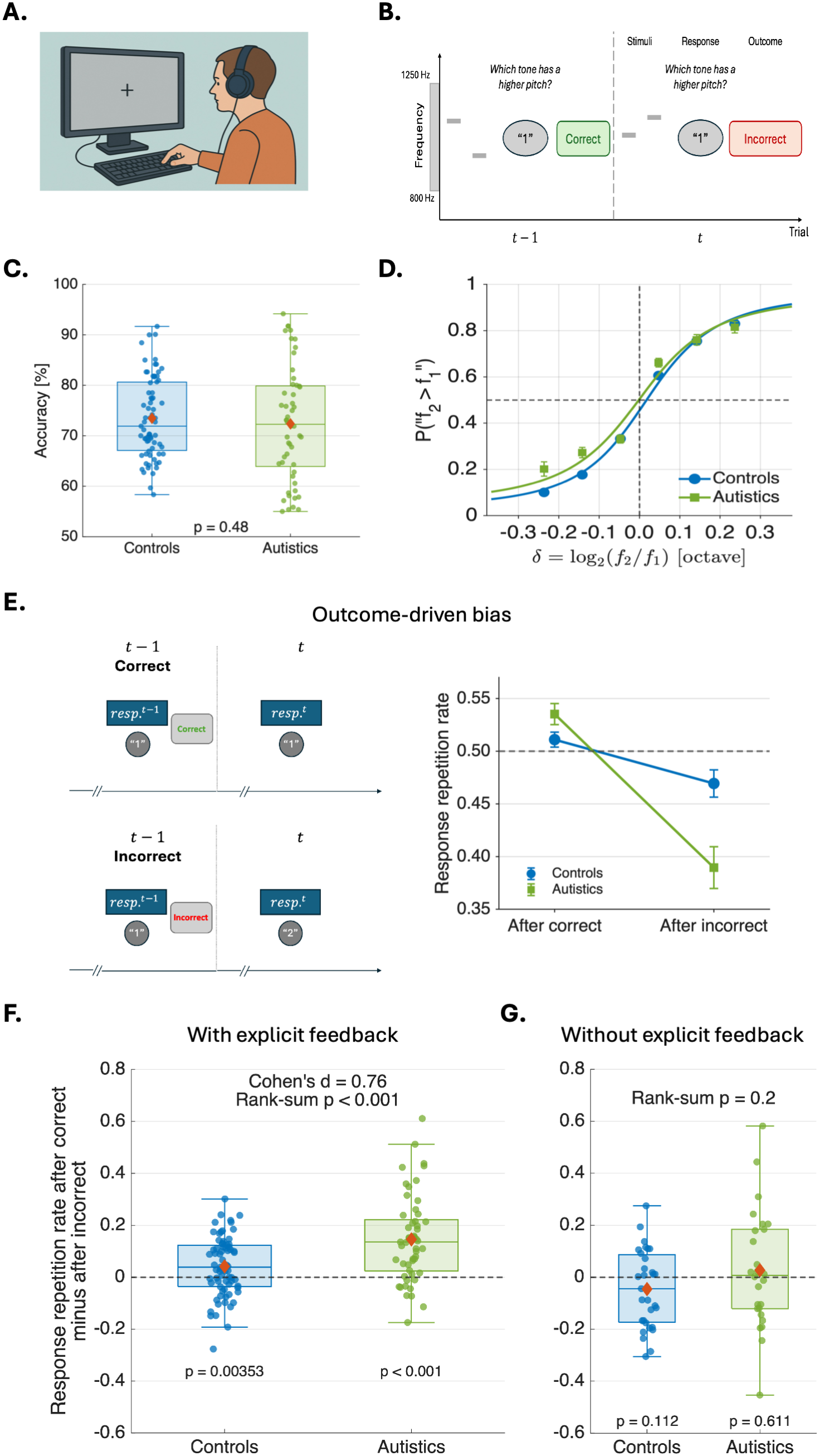
Human two-tone pitch discrimination task - Outcome bias is substantially larger in humans with autism. A. Human task setup. Adult participants performed a two-tone pitch discrimination task. The participant sat in front of a monitor and wore headphones. On each trial, they heard two sequential pure tones and indicated by key press (“1” or “2”) whether the first (*f*_1_) or second (*f*_2_) tone had a higher pitch. **B. Task structure and trial independence.** Two consecutive trials (*t* − 1 and *t*) are illustrated. Each trial comprised two 50-ms pure tones (800–1250 Hz), with tone onsets separated by 2 s. Participants indicated which tone had the higher pitch and had 1,300 ms to respond from onset of the second tone. Responses were followed by 400-ms visual feedback indicating “Correct”, “Incorrect”, or an occasional “Miss” (no response within the response-time window). The next trial began 4 s after onset of the first tone of the preceding trial, irrespective of response time. Tone pairs were sampled independently across trials; thus, feedback on trial t-1 provided no information about the correct response on trial t. **C. Overall accuracy**. Mean accuracy per participant (71 controls, blue; 53 autistic participants, green). Boxes show median and interquartile range; whiskers extend to the most extreme non-outlying observations within 1.5× the interquartile range; red diamonds show group means. Overall accuracy did not differ between groups (Wilcoxon rank-sum test, p = 0.479). **D. Psychometric functions**. Probability of responding that the second tone had a higher pitch, plotted as a function of the frequency interval in octaves, 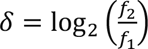, between the second (*f*_2_) and first (*f*_1_) tones. Psychometric slopes did not differ reliably between groups (p=0.353). Points and error bars show mean response probability ± SEM across participants within stimulus-evidence bins. Curves show group-average predictions from the trial-level logistic mixed-effects model used for statistical inference. Controls are shown as blue circles and autistic participants as green squares. **E. Outcome-driven bias.** Left, schematic illustration of two consecutive trials (*t* − 1 and *t*). *Outcome-driven bias* is defined as the difference in response repetition following correct versus incorrect feedback on the previous trial, *P*(*repeat* | *previous correct*) −*P*(*repeat* | *previous incorrect*), although feedback on *t* − 1 provides no information about the correct response in trial *t*. Right, observed response repetition rates following correct and incorrect feedback (71 controls, blue circles; 53 autistic participants, green squares; mean ± SEM across participants). **F. Outcome-driven bias with explicit feedback.** Outcome bias calculated per participant (71 controls, blue; 53 autistic participants, green) as the response repetition rate after correct trials, minus the response repetition rate after incorrect trials. Each point represents one participant. Boxes indicate the median and interquartile range, whiskers extend to the most extreme values within 1.5× the interquartile range, and diamonds indicate group means. The dashed line indicates zero outcome bias. Autistic participants show a large and highly significant outcome bias (Wilcoxon signed-rank test, p < 0.001), which is substantially larger than controls’ (Cohen’s d = 0.76; Wilcoxon rank-sum test, p < 0.001). **G. Outcome bias without explicit feedback.** Outcome bias calculated per participant among participants who also completed a closely related version of the task without explicit correct/incorrect feedback (31 controls, blue; 26 autistic participants, green). Outcome bias was not significantly different from zero in either controls (Wilcoxon signed-rank test, p = 0.112) or autistic participants (p = 0.611), and did not significantly differ between groups (Wilcoxon rank-sum test, p = 0.200).

Overall response repetition was close to the neutral 50% level in both groups (neurotypicals: 50.0%; autistics: 49.1%) and did not differ between groups (Wilcoxon rank-sum, p = 0.560; Fig. S1). We then quantified how this repetition was modulated by the outcome of the preceding trial. Outcome bias was defined as the difference between the probability of repeating the previous response following a correct trial and following an incorrect trial (Fig. 1E). Since tone pairs were sampled independently across trials, the preceding outcome provided no information about the correct response on the next trial. Both groups showed an outcome bias, but its magnitude differed markedly between groups. The bias was modest in neurotypicals (0.042 ± 0.014, Wilcoxon signed-rank, p = 0.004), but substantially larger in autistic participants (0.146 ± 0.023, p < 0.001). The between-group difference was large and highly significant (Cohen’s d = 0.76, Wilcoxon rank-sum, p < 0.001; Fig. 1F). The autism-related increase in outcome-driven bias remained robust when the same participant-level analysis was repeated separately after excluding participants who reported an ADHD diagnosis, participants with accuracy below 65%, or participants with a Block Design score(Wechsler, 2008) below 8 (Fig. S2), arguing against ADHD comorbidity, poor task performance, or lower general cognitive ability as explanations for the effect.

We additionally assessed outcome bias at the trial level using a logistic mixed-effects model controlling for current sensory evidence, the influence of the preceding trial’s stimuli, and general response repetition. Previous correctness did not modulate repetition of the previous response in neurotypical participants (*β*=-0.002, where *β* denotes the fixed-effect coefficient on the log-odds scale; 95% CI [-0.30,0.30], p=0.988), whereas this outcome-dependent modulation was pronounced in autistic participants (*β*=1.21, 95% CI [0.88,1.55], p<0.001). Accordingly, the interaction between group, previous response, and previous correctness was highly significant (*β*=1.22, 95% CI [0.77,1.67], p<0.001; ratio of odds ratios =3.37). A likelihood-ratio comparison with a reduced model lacking this group difference in outcome bias confirmed the interaction (*χ*^2^(1) =25.69, p<0.001).

In the same cohort, autistic adults showed weaker perceptual recency bias, consistent with previous findings (Lieder et al., 2019; Zuk et al., 2026). We quantified this recency bias as the difference in accuracy between trials on which attraction of the current trial’s first tone toward the preceding tone pair’s mean log frequency would favor or oppose the correct response. This accuracy difference was smaller in autistic than in neurotypical adults (22.1 versus 32.4 percentage points, Cohen’s d = 0.69, P < 0.001, Fig. S4). The trial-by-trial model likewise showed a weaker influence of the preceding mean stimulus in autistic adults (group × recent stimulus history, β = −1.62, 95% CI [−2.36, −0.87], P < 0.001).

To assess whether outcome bias reflected externally provided outcome information rather than solely participants’ internal monitoring of response correctness, we examined a group of participants who also completed a closely related version of the task without explicit correct/incorrect feedback. Without feedback, outcome bias was not significantly different from zero in either neurotypical participants (N=31; −0.046±0.027, p=0.11) or autistic participants (N=26; 0.027±0.044, p=0.611), and the groups did not significantly differ (p=0.20; Fig. 1G). Critically, within these same participants, outcome bias was significantly lower without feedback, both in neurotypicals (mean reduction=0.099, paired signed-rank p=0.013) and autistic participants (mean reduction=0.126, p=0.030). The magnitude of the reduction did not differ between groups (group-by-feedback-condition interaction, p=0.673; Wilcoxon rank-sum comparison of individual feedback-related changes, p=0.516). Thus, outcome bias depended strongly on externally provided outcome information in both groups and could not be explained solely by participants’ internal monitoring of response correctness.

We next asked whether reliance on previous outcomes diminished as the frequency difference between the current two tones increased. Extending the trial-level response model to include continuous evidence strength revealed reduced outcome-dependent response persistence with larger frequency differences in neurotypical participants (previous response × previous correctness × evidence strength: β = −4.93, 95% CI [−8.80, −1.05], P = 0.013). In autistic participants, however, no such attenuation was detected (β = −0.47, 95% CI [−4.71, 3.78], P = 0.829). The direct group difference in this modulation was not significant (P = 0.129). Consistent with this pattern, in a secondary median-split analysis, with trials divided into harder and easier trials based on the pooled median absolute log-frequency difference, outcome bias decreased from Hard to Easy trials in neurotypical participants (mean Easy-Hard change, Δ=-0.068; two-sided Wilcoxon signed-rank test, P=0.009), but not in autistic participants (Δ=-0.010, P=0.968); the between-group difference in these changes did not reach significance (P=0.070).

We then asked whether accuracy differed between congruent and incongruent trials even when sensory evidence was strong. A trial was congruent if repeating the previous response after success or switching after failure would yield the correct response on the current trial. Autistic participants were more accurate on congruent than on incongruent trials, whereas no significant congruence effect was detected in neurotypical participants. The trial-level model showed a significant group × congruence interaction (β = 0.66, 95% CI [0.26, 1.06], P = 0.001). The participant-level analysis likewise showed that the accuracy difference between congruent and incongruent trials was 9.6 percentage points larger in autistic than in neurotypical participants (Cohen’s d = 0.62, two-sided Wilcoxon rank-sum P = 0.002, Fig. S3).

### Enhanced outcome bias in 16p11.2 deletion mice

Finding enhanced outcome dependence in a simple perceptual task raised the possibility that it reflects a basic decision process. We therefore asked whether a similar enhancement is present in mice carrying the 16p11.2 deletion, a recurrent genetic variant associated with autism in humans. Juvenile wild-type and 16p11.2 deletion mice were trained on an automated Go/No-Go auditory discrimination task (Fig. 2A–D (Maor et al., 2020; Praegel et al., 2025)). Each trial contained a single tone: licking to low-frequency Go tones (7.1 kHz) was rewarded, whereas licking to high-frequency No-Go tones (14.1 kHz) was followed by white noise and a timeout. No-lick responses (misses and correct rejections) were neither rewarded nor punished. After one week of training on this easy one-octave discrimination, mice spent another week on a mixed-difficulty task containing both easy and harder (0.25-octave) tone pairs (Fig. 2B), in addition to low-probability unrewarded catch tones (Fig. 2C, light blue, dark blue, and black, respectively). Subsequent analyses included 11 heterozygous 16p11.2 deletion-positive (Autistic) mice, and 23 deletion-negative/non-carrier siblings (wild-type control) mice that met the predefined learning criterion (see Methods).

**Figure 2:**
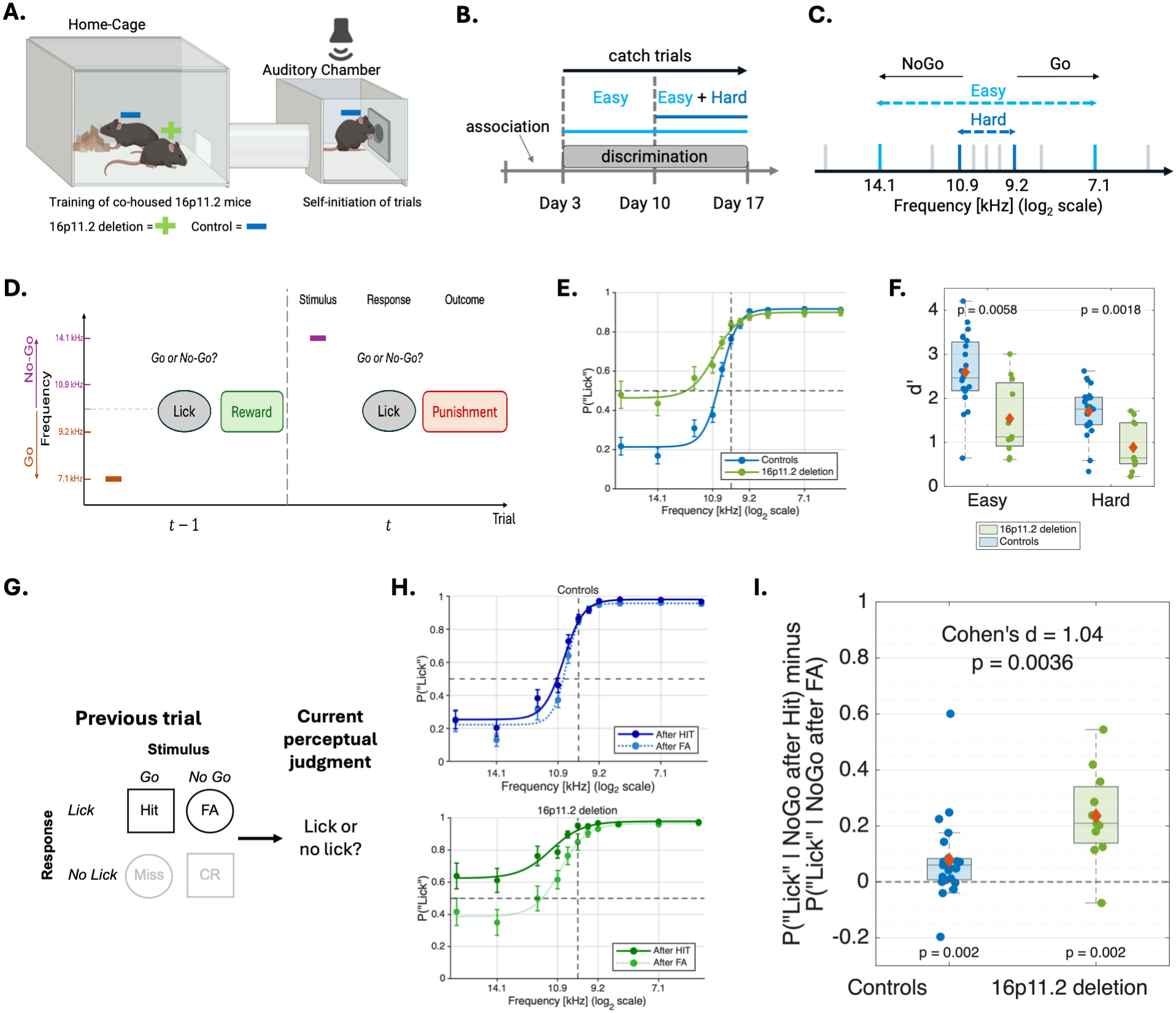
Mice Go/No-Go pitch discrimination task - Outcome-driven bias is substantially larger in 16p11.2 deletion mice. **A. The Educage** - an automated behavioral system consisting of a home cage connected to an auditory behavioral chamber (Praegel et al., 2025). Mice freely accessed the chamber, where entry triggered presentation of a pure tone. Responses were made by licking a spout, and outcomes (reward or punishment) were made according to stimulus category (see panel D). Individual performance was tracked using RFID chips, allowing continuous monitoring throughout training. Mice carrying the 16p11.2 deletion and their wild-type littermates were co-housed and trained together, with experimenters blinded to genotype. **B. Training protocol across weeks. C. Pure-tone stimuli.** Mice discriminated between pure tones differing in frequency. In the Easy condition, the Go tone was 7 kHz and the NoGo tone 14.1 kHz (one octave apart). In the Hard condition, the Go and NoGo tones were separated by a quarter of an octave (9.2 kHz and 10.9 kHz, respectively). Easy Go, Easy NoGo, Hard Go, and Hard NoGo trials each occurred with equal probability (23%). In addition to standard trials, low-probability unrewarded catch tones were interleaved (grey bars): the category boundary tone 10 kHz occurred with 2% probability, and six additional catch tones spanning the stimulus range (1% each). **D. Structure of the Go/NoGo task.** A schematic illustration of two consecutive trials (*t* − 1 and *t*). Each trial began with a presentation of a 300-ms pure tone (Go or NoGo). Licking responses were registered within a 2-s response window following stimulus onset. Licks to Go stimuli (Hits) were rewarded with a drop of sugar water, whereas licks to NoGo stimuli (False Alarms) were punished with a 2-s white-noise and a 5-s timeout. Withholding licking during Go (Miss) or NoGo (Correct Rejection) trials was not reinforced. Trials were self-initiated by chamber entry, with a minimum inter-trial interval (ITI) of 300 ms. **E. Psychometric curves.** Lick probability as a function of tone frequency (log_2_ scale) in the mixed-difficulty stage of training (controls, blue; 16p11.2 deletion mice, green). Lick probability was high for Go tones and decreased monotonically with increasing frequency toward the NoGo range in both groups. Yet, 16p11.2 deletion mice showed a shallower slope. Elevated lick rates were observed in the NoGo frequency range, consistent with a licking preference, which was more pronounced in 16p11.2 deletion mice. Points and error bars show mean lick probability ± SEM across mice at each frequency; curves show descriptive four-parameter logistic fits. **F. Discrimination sensitivity (d’) distribution** in the mixed-difficulty stage of training, shown separately for Easy and Hard discriminations in control and 16p11.2 deletion mice. Dots represent individual mice, boxes show medians and interquartile ranges, and red diamonds indicate group means. Between-group comparisons used two-sided Wilcoxon rank-sum tests. **G. Schematic representation of the four possible outcomes on the previous trial** in the Go/NoGo task: Hit, Miss, False Alarm (FA), and Correct Rejection (CR). The outcomes in bold, Hit and FA, involve the same previous response (licking) but different outcomes (reward vs punishment). **H. Psychometric curves for control** (top, blue) **and deletion** (bottom, green) **mice** showing the lick probability as a function of the current tone frequency (log_2_ scale), **conditioned on whether the previous lick was a Hit** (solid line) **or a FA** (dashed line). Points and error bars show mean lick probability ± SEM across mice; curves show descriptive four-parameter logistic fits separately following Hits and FAs. The difference between the curves was substantially larger in 16p11.2 deletion mice, and remained pronounced, or increased, for frequencies farther from the category boundary. **I. Outcome-driven bias** in individual mice, quantified on NoGo trials (f > 10.5kHz) as the difference in lick probability following a Hit versus following an FA on the preceding trial. Dots represent individual mice (controls, blue; 16p11.2 deletion mice, green), boxes show medians and interquartile ranges, and red diamonds indicate group means. Outcome-driven bias was substantially larger in 16p11.2 deletion mice than in controls (Cohen’s d = 1.04; two-sided Wilcoxon rank-sum test, p = 0.0036).

Both groups acquired stimulus-guided behavior, with licking probability decreasing as tone frequency increased (GLMM log-frequency regression coefficient: *β*=-5.683, SE = 0.462, p<0.001; Fig. 2E). However, this frequency dependence was significantly weaker in deletion mice than in controls (group-by-frequency interaction: *β* = 2.722, *SE* = 0.812, *p* < 0.001), and deletion mice showed a higher overall tendency to lick (group effect: *β* = 0.487, *SE* = 0.194, *p* = 0.012). Consistent with their flatter psychometric function (Fig. 2E), deletion mice showed significantly lower discrimination sensitivity (d’) than wild-type controls for both the easy discrimination (controls: 2.59 ± 0.17, deletion: 1.54 ± 0.25, Wilcoxon rank-sum, *p* = 0.0058) and the hard discrimination (controls: 1.71 ± 0.12, deletion: 0.89 ± 0.17, *P* = 0.0018; Fig. 2F).

To quantify the influence of previous outcomes, we focused on current No-Go trials, because licking probability was near ceiling on current Go trials. We compared licking following a rewarded lick on the preceding trial (Hit) with licking following a punished lick (False Alarm) (Fig. 2G). Because both conditions followed the same preceding action–a lick–the difference in subsequent licking quantified outcome-dependent response persistence while holding the preceding action constant. Deletion mice showed substantially greater outcome-driven bias than controls. Namely, compared with controls, deletion mice showed a significantly larger difference in licking following rewarded versus punished licks (Fig. 2H); i.e., *P*(lick_t_|Hit_t–1_) − *P*(lick_t_|FA_t–1_) significantly differed between groups (deletion: 0.236±0.050; controls: 0.079±0.030; difference =0.158; t(32)=2.82, p=0.008, Cohen’s d=1.04; Wilcoxon rank-sum p=0.0036; Fig. 2I). A trial-level logistic mixed-effects model accounting for current frequency and mouse-specific variability confirmed a significant group-by-previous-outcome interaction (*β* = 0.673, *SE* = 0.308, *p* = 0.029; *odds ratio* = 1.96, 95% *CI* [1.07,3.59]).

We also examined response repetition (momentum), i.e., the tendency to lick more often following a lick than a no-lick on the preceding trial. We therefore compared current licking following a False Alarm (previous lick) versus a Correct Rejection (previous no-lick), which holds the preceding stimulus category (No-Go) constant. Both groups tended to lick more often after a False Alarm than after a Correct Rejection. The between-group comparison reached significance on current Go (p = 0.0185) trials but not on current No-Go trials (p = 0.0713, Fig. S6).

To test whether the enhanced outcome bias could instead reflect longer-lasting fluctuations in response tendency, we repeated the analysis while controlling for recent licking rate, which provided a behavioral measure of the mouse’s local response tendency. The group × previous-outcome interaction remained significant when controlling for licking rate over the preceding 3, 5, or 10 trials (all p ≤ 0.021; Fig. S7). Thus, the enhanced outcome dependence was not accounted for by longer-timescale fluctuations in response tendency.

Finally, we asked whether outcome dependence was similarly modulated by the strength of current sensory evidence in mice. Outcome-driven bias decreased in wild-type mice as stimuli were farther away from the Go/No-Go boundary and discrimination became easier. In contrast, deletion mice continued to rely strongly on previous outcomes even when the current stimulus provided clear evidence for withholding a lick. Accordingly, the modulation of the previous-outcome effect by distance from the category boundary differed between groups (group-by-previous-outcome-by-distance interaction: *β*=1.170, SE =0.188, p=4.85× 10^−10^).

Importantly, enhanced outcome bias was distinct from a general tendency to repeat previous responses. Although 16p11.2 deletion mice showed an elevated overall tendency to lick and a tendency toward greater response repetition, the enhanced outcome bias remained when the preceding action was held constant and persisted after accounting for longer-lasting fluctuations in licking tendency. Such differences in response inhibition or persistence may reflect broader behavioral features that frequently co-occur with autism, including those associated with attention-deficit/hyperactivity disorder (ADHD), rather than the autism-related alteration identified here. Indeed, ADHD is highly comorbid with autism in humans, and hyperactivity has been reported in 16p11.2 deletion mice (Portmann et al., 2014; Angelakos et al., 2017; Taylor et al., 2021). Importantly, in humans, autistic participants did not show increased response repetition, probably due to the serial comparison structure of the task (Raviv et al., 2012).

## Discussion

Recent response outcomes had a stronger influence on perceptual decisions in autistic adults and in 16p11.2 deletion mice than in their respective controls, even when the current sensory evidence was strong. In the human experiment, autistic and neurotypical adults discriminated pitch with similar accuracy and did not differ significantly in their overall response repetition rates. With explicit feedback, the difference in repetition after correct versus incorrect responses was larger in autistic adults than in neurotypical adults. When the same participants performed the task without explicit feedback, outcome bias was smaller in both groups and did not differ significantly from zero in either group. In a visual evidence accumulation task, Chakravarty et al. (2026) likewise estimated stronger win–stay and lose–switch biases in autistic adolescents than in their typically developing siblings. In our adult cohort, enhanced outcome dependence was accompanied by weaker attraction to the preceding tone, suggesting that recent outcomes and recent stimuli are differentially weighted in perceptual decisions. In the mouse experiment, the preceding action was a lick in both conditions. On subsequent No-Go trials, the difference in licking probability after a rewarded versus a punished lick was larger in deletion mice than in their wild-type littermates, even after accounting for recent licking rate. The corresponding enhancement of outcome dependence in 16p11.2 deletion mice provides a tractable route for investigating the neural circuits underlying this behavioral phenotype (Praegel et al., 2025).

Previous accounts interpreted reduced susceptibility to several cognitive biases in autism as reflecting enhanced rationality (Rozenkrantz et al., 2021). Consistent with this account, autistic adults were recently found to assign less reward value to outcome-irrelevant features, such as the spatial position of a rewarded stimulus (Ben-Artzi et al., 2026). Our findings reveal an important complement: although the outcome of the preceding response carried no information about the correct response on the current trial, autistic participants were more strongly influenced by it. Thus, autism may not be characterized by generally reduced susceptibility to bias, but by differences in how distinct sources of recent information update subsequent decisions. Autistic individuals show slower updating of perceptual and motor representations based on recent experience (Lieder et al., 2019; Vishne et al., 2021; Kasten et al., 2023), whereas our findings reveal greater weighting of recent response outcomes. This differential weighting may reflect differences in how recent experience is integrated to guide perception (Tsujita et al., 2025) and action (Marko et al., 2015), with predictive computations proposed to operate from sensory processing to higher-level cognitive and social inference (Koster-Hale and Saxe, 2013). Outcome information may become available more directly following a decision, whereas incorporating recent sensory or motor information requires updating internal representations, consistent with evidence that feedback and stimulus statistics influence distinct stages of perceptual decision-making (Loewenstein et al., 2021). Such differences could involve interactions between medial frontal systems implicated in monitoring response outcomes and using reinforcement history to guide subsequent behavior (Behrens et al., 2007; Rushworth, 2008), and more posterior systems representing sensory information. One possibility is that slower access to, or integration of, previous sensory representations results from reduced long-range communication between these systems, consistent with reports of reduced frontal–posterior connectivity in autism (Just et al., 2012). Whether differences in the dynamics of information integration can account for the enhanced influence of recent outcomes and reduced influence of sensory history observed here remains to be tested directly.

## Materials and Methods

### Human experiment

#### Participants

The final analyzed human sample comprised 124 adults: 71 neurotypical participants (13 females; age, 26.17 ± 3.92 years, mean ± SD) and 53 autistic participants (9 females; age, 26.28 ± 5.28 years). Participants with autism, with no language difficulties as assessed by self-report and reading scores, were recruited through clinicians, support centers and designated facilities. All had community-based diagnoses conducted by multidisciplinary teams of medical specialists using standard diagnostic tools, including the Autism Diagnostic Interview–Revised (ADI-R (Lord et al., 1994)), Autism Diagnostic Observation Schedule–Generic (ADOS-G (Lord et al., 2000)) and Childhood Autism Rating Scale (CARS(Schopler et al., 1980)), to ensure that participants met DSM-IV criteria (American Psychiatric Association, 2000).

Groups were matched for age, gender and general cognitive skills, assessed using the Block Design subtest of the Wechsler Adult Intelligence Scale, a standardized measure of visuospatial reasoning (Wechsler, 2008). Block Design scores were 12.55 ± 2.80 for neurotypical and 12.28 ± 3.85 for autistic participants. The groups did not differ in age (Wilcoxon rank-sum test, P = 0.907), Block Design score (P = 0.976), or sex distribution (Fisher’s exact test, P = 1.000). By contrast, and as expected, autistic participants had significantly higher scores on the self-reported 50-item Autism-Spectrum Quotient (AQ-50 (Baron-Cohen et al., 2001); continuous score range, 0–150) than neurotypical participants (77.25 ± 18.79 versus 53.74 ± 12.99; Cohen’s d = 1.50, Wilcoxon rank-sum test, P < 0.001).

Participants with pitch-discrimination accuracy below 55% or above 95% were excluded. This criterion excluded 2 neurotypical participants (both above 95% accuracy) and 14 autistic participants (7 below 55% and 7 above 95%).

Of the 124 participants included in the present analysis, 62 (35 neurotypical and 27 autistic adults) contributed pitch-discrimination data that were also analyzed in Zuk et al. (2026). That study examined how the difficulty and correctness of the preceding decision affected the updating of perceptual bias and did not report the analyses, results, or figures presented here on choice repetition after correct versus incorrect responses.

Participants provided written informed consent and were compensated for their participation. All experimental methods were approved by the Ethics Committee of the Psychology Department of the Hebrew University.

#### Auditory discrimination task

The experiment was implemented using Psychtoolbox in MATLAB (MathWorks). On each trial, participants were sequentially presented with two 50-ms pure tones with 5-ms onset and offset sine ramps. Tone frequencies ranged from 800 to 1,250 Hz and were sampled such that both tones in a pair were either above or below 1,000 Hz, as in Jaffe-Dax et al. (2017). The ratio between the two frequencies ranged from 1.01 to 1.25 (0.17–3.86 semitones). Tone onsets were separated by 2000 ms. Participants indicated which tone had the higher pitch by pressing “1” for the first tone or “2” for the second tone and had 1,300 ms from onset of the second tone to respond. Feedback was presented for 400 ms immediately following the response. The next trial began 4 s after onset of the first tone of the preceding trial, irrespective of response time. Tone pairs were sampled independently across trials, such that the outcome of one trial provided no information about the correct response on the subsequent trial.

Before the experiment, participants completed 10–30 training trials in blocks of 10. To facilitate discrimination during training, tone frequencies ranged from 600 to 1,600 Hz and frequency ratios from 1.35 to 1.40 (5.20–5.83 semitones). Participants proceeded to the main experiment after achieving at least 8 correct responses in a 10-trial training block or after completing three training blocks. The main experiment comprised 121 trials without breaks.

##### Feedback conditions

Participants completed one or more of three feedback versions. Each contributed one session to the primary analysis. In the informative-feedback condition, correct responses were followed by the word “Correct” in green and incorrect responses by “Incorrect” in red. In the salient-feedback condition, the same correctness information was presented more saliently using larger text and a colored background, in the participant’s mother tongue. In the monetary-feedback condition, correct and incorrect responses were associated with +10 NIS and −10 NIS, respectively. These trial-wise monetary outcomes did not determine participants’ final compensation, which was the same across participants. If no response was made within the response window, “Miss” was displayed. The task was primarily administered in the laboratory as part of an EEG experiment; 3 neurotypical and 3 autistic participants completed the informative-feedback condition online. To maximize sample size while maintaining statistical independence, each participant contributed only one explicit-feedback session to the primary analysis. When more than one explicit-feedback session was available, one session was selected according to a predefined protocol priority: informative feedback, salient feedback, and monetary feedback. Both the enhanced outcome-driven bias and reduced perceptual recency were directionally consistent across the different feedback protocols (Fig. S5; Table ST1).

#### Behavioral analysis

##### Overall performance

was calculated separately for each participant as the proportion of correct responses across trials in which a response was made; missed trials were excluded. Group differences in participant-level accuracy were assessed using a two-sided Wilcoxon rank-sum test.

##### Psychometric sensitivity

was assessed using a generalized linear mixed-effects model (GLMM) relating participants’ choices to the sensory evidence available on the current trial. Signed sensory evidence was defined as 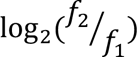, such that positive values indicated that the second tone was higher in frequency than the first. Responses were coded as 0 when the first tone was judged higher and 1 when the second tone was judged higher. The model included sensory evidence, group and their interaction as fixed effects, with participant-specific random intercepts and slopes for sensory evidence: *resp* ∼ *signedEvidence* ∗ *group* + (1 + *signedEvidence* | *participant*). A binomial distribution with a logit link function was used. Group differences in psychometric sensitivity were assessed from the group × sensory-evidence interaction and, additionally, by likelihood-ratio comparison of the full model with a reduced model in which the sensory-evidence slope was constrained to be common across groups.

For visualization in Fig. 1D, group-average response probabilities were obtained from the fitted GLMM by averaging over the estimated distribution of participant-specific intercepts and slopes.

##### Outcome-driven bias and trial-level sequential effects

To quantify the influence of recent outcomes on subsequent decisions, we calculated an outcome-driven bias separately for each participant as *P*(*repeat* ∣ *previous correct*) − *P*(*repeat* ∣ *previous incorrect*), where repetition was defined as making the same response on two consecutive trials. First trials and transitions involving a missed response on either the current or preceding trial were excluded. Outcome-driven bias was compared between groups using a two-sided Wilcoxon rank-sum test, and effect size was quantified using Cohen’s d.

To assess outcome-dependent response persistence at the trial level while accounting for other sources of sequential dependence, we fitted a logistic generalized linear mixed-effects model predicting the current response (0, first tone judged higher; 1, second tone judged higher).

Current sensory evidence was defined as 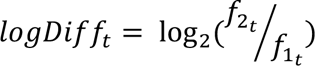. To account for recent stimulus history, *d*_1_ was defined as the log-frequency of the current first tone relative to the mean log-frequency of the two tones on the preceding trial:

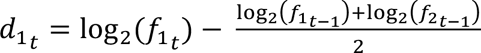. Previous response was coded 0/1, and previous correctness was centered as *prevCorrectCentered* = *previousFeedback* − 0.5, yielding values of −0.5 and +0.5 for incorrect and correct preceding trials, respectively. Group was categorical with neurotypical participants as the reference group. The model was:

*resp* ∼ *logDiff* ∗ *group* + *d*_1_ ∗ *group* + *previousResponse* ∗ *prevCorrectCentered* ∗ *group* + (1 + *logDiff* + *previousResponse* + *previousResponse*: *prevCorrectCentered* + *d*_1_ |*participant*). The previous-response × previous-correctness × group interaction tested whether the outcome of the preceding response modulated response persistence differently between groups. The model was fitted with a binomial distribution, logit link and Laplace approximation. Sequential analyses included only immediately consecutive trials with valid current and preceding responses, valid preceding-trial correctness and valid sensory-history variables; first trials and transitions across sequence boundaries were excluded. The analysis comprised 14,273 transitions from all 124 participants (8,296 from 71 neurotypical and 5,977 from 53 autistic participants). Significance of the group difference in outcome bias was additionally assessed by likelihood-ratio comparison with a reduced model omitting only the group interaction in outcome modulation while retaining the same lower-order terms and random-effects structure.

##### No-feedback

To assess the contribution of explicit outcome information to outcome-driven bias, we analyzed a group of participants who also completed a closely related version of the two-tone discrimination task without explicit correct/incorrect feedback. The analysis included 31 neurotypical and 26 autistic participants who met the same inclusion criteria as in the main explicit-feedback analysis. For each participant, 60 trials with a 4-s inter-trial interval were analyzed. Although trial-by-trial correctness was not explicitly presented to participants, correctness was determined offline from the presented stimuli and participants’ responses.

Outcome-driven bias was calculated as in the explicit-feedback analysis, as *P*(*repeat* ∣ *previous correct*) − *P*(*repeat* ∣ *previous incorrect*). First trials and transitions involving a missed response on either the current or preceding trial were excluded. Outcome bias was tested against zero within each group using two-sided Wilcoxon signed-rank tests and compared between groups using a two-sided Wilcoxon rank-sum test.

To assess the effect of explicit feedback within participants, outcome bias in the no-feedback condition was compared with outcome bias from the selected explicit-feedback session completed by the same participants. The feedback-related change in outcome bias was defined as outcome bias with explicit feedback minus outcome bias without explicit feedback. Within-group changes were assessed using two-sided Wilcoxon signed-rank tests. Whether the effect of feedback differed between groups was assessed using a linear mixed-effects model of participant-level outcome bias, with group, feedback condition (explicit versus no explicit feedback), and their interaction as fixed effects and participant as a random intercept:

*OutcomeBias* ∼ *Group* ∗ *FeedbackCondition* + (1|*Participant*). The group × feedback-condition interaction tested whether the effect of explicit feedback differed between groups. In addition, participant-level feedback-related changes were compared between groups using a two-sided Wilcoxon rank-sum test.

##### Modulation of outcome bias by current sensory evidence

To test whether the influence of previous outcomes varied with current sensory evidence, evidence strength was defined as 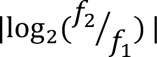. We fitted a trial-level logistic mixed-effects response model including evidence strength and its interactions with previous response, previous-trial correctness, and group. Previous correctness was coded as 0 for an incorrect and 1 for a correct preceding trial. The model was: *resp* ∼ *logDiff* ∗ *group* + *d*_1_ ∗ *group* + *previousResponse* ∗ *prevCorrect* ∗ *evidenceStrengt*ℎ ∗ *group* + (1 + *logDiff* + *previousResponse* + *previousResponse*: *prevCorrect* | *participant*). The previous-response × previous-correctness × evidence-strength interaction quantified evidence-dependent modulation of outcome persistence within each group, and the corresponding four-way interaction tested whether this modulation differed between groups.

As a secondary characterization, trials were divided into Hard and Easy trials at the pooled median evidence strength (0.1031 octaves), with values at or below the median classified as Hard and values above the median as Easy. Outcome bias was calculated separately for each difficulty level and participant, and Easy−Hard changes were tested using two-sided Wilcoxon signed-rank tests within groups and a two-sided Wilcoxon rank-sum test between groups.

##### Performance consequences under strong sensory evidence

To test whether outcome bias affected performance when sensory evidence was strong, high-evidence trials were defined as the pooled upper quartile of absolute log-frequency difference 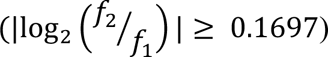.

The outcome-associated response tendency was defined as repeating the previous response following a correct trial and switching following an incorrect trial. Trials were classified as congruent when this tendency corresponded to the correct current response and incongruent otherwise. Current evidence strength was defined as 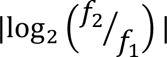 and centered across the selected high-evidence trials; previous-trial correctness was coded as 0 for incorrect and 1 for correct. High-evidence accuracy was analyzed using a trial-level logistic mixed-effects model: *accuracy* ∼ *group* ∗ *congruence* + *evidenceStrengt*ℎ*_c_* + *previousCorrectness* + (1 + *congruence* | *participant*). The group × congruence interaction tested whether the effect of outcome congruence on accuracy differed between groups. The model was fitted with binomial errors, a logit link, and Laplace approximation. Participant-level congruence effects, defined as congruent minus incongruent accuracy, were additionally evaluated using two-sided Wilcoxon signed-rank tests within groups and a two-sided Wilcoxon rank-sum test between groups; Cohen’s d quantified the standardized between-group difference (Fig. S3).

##### Perceptual recency bias

Perceptual recency bias was quantified as the influence of the preceding trial’s stimuli on the current perceptual judgment. For each trial *t*, the preceding stimulus context was defined as the mean log frequency of the two tones presented on trial *t* − 1, 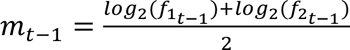. Assuming attraction of the representation of the current first tone toward this preceding stimulus context, trials were classified as Bias+ when this attraction increased the perceived difference between the two current tones and thereby facilitated the correct discrimination, and as Bias− when it decreased the perceived difference and thereby impaired discrimination. Perceptual recency was quantified for each participant as the difference in accuracy between Bias+ and Bias− trials. Within-group effects were assessed using two-sided Wilcoxon signed-rank tests and the between-group difference using a two-sided Wilcoxon rank-sum test.

A complementary trial-level logistic mixed-effects analysis quantified stimulus-history effects continuously. The position of the current first tone relative to the preceding stimulus context was defined as *d*_1_*_t_* = *log*_2_(*f*_1_*_t_*) − *m_t_*_–1_. The model was: *resp* ∼ *logDiff* ∗ *group* + *d*_1_ ∗ *group* + *previousResponse* ∗ *previousCorrectness_c_* ∗ *group* + (1 + *logDiff* + *previousResponse* + *previousResponse*: *previousCorrectness_c_* + *d*1 | *participant*), where 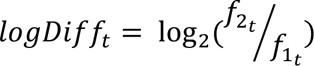 represented signed current sensory evidence and previous-trial correctness was centered as *previousCorrectness_c_* = *previousCorrectness* − 0.5. The group × d_1_ interaction tested whether the influence of the preceding stimulus context differed between groups. The model was fitted with a binomial distribution, logit link and Laplace approximation.

## Mouse experiment

### Animals

A total of 37 juvenile mice were included in this study: 26 wild-type littermates (22 males, 4 females) and 11 heterozygous 16p11.2 deletion mice (10 males and 1 female). The deletion line (B6129S-Del(7Slx1b-Sept1)4Aam/J; Jackson Laboratory, stock no. 013128) was maintained on a mixed B6;129 genetic background. Mice were weaned at postnatal day p20 and housed under a 12/12 light-darkness cycle with food and water available ad libitum, when water was obtained exclusively through a port in the auditory chamber. All experiments were approved by the Institutional Animal Care and Use Committee (IACUC) at the Hebrew University of Jerusalem, Israel (Permit Number: NS-22-16897-3).

### RFID Implantation

Twenty-four hours before the start of behavioral training in the automated home-cage, mice were implanted with a radio frequency identification (RFID) chip (Trovan, EX). Animals were anesthetized with 2% isoflurane with pure O2 as carrier. RFID chips were implanted under the scruff. After implantation, mice were injected with 5 mg/kg of Rimadyl solution to alleviate any possible pain from the implantation.

### Automated home-cage training (the ‘Educage’)

Behavioral training was performed in the automated Educage system (Maor et al., 2020), which allows mice to perform auditory discrimination while housed in social groups. Mice received water supplemented with 5% sucrose. Upon entering the behavioral chamber, the mouse was identified via its RFID tag and a trial was initiated automatically. Auditory stimuli were delivered through a calibrated free-field speaker positioned above the chamber, and licking responses were monitored during a 2-s response window following stimulus presentation.

### Auditory discrimination task

Following an initial habituation period, mice were trained in two successive phases of an auditory Go/No-Go frequency discrimination task. During the easy-only training phase, mice learned to discriminate between a Go tone (7.07 kHz) and a No-Go tone (14.14 kHz), separated by one octave. After one week, mice progressed to a mixed-difficulty phase, in which the original easy discrimination remained intermixed with a more difficult discrimination between a Go tone (9.17 kHz) and a No-Go tone (10.91 kHz), separated by 0.25 octave. Both frequency pairs were geometrically centered around 10 kHz.

Auditory stimuli consisted of 300-ms pure tones presented at 72 dB SPL in randomized order. Licking responses to Go stimuli (Hits) were rewarded with a small sucrose-water reward. Licking responses to No-Go stimuli (False Alarms) were followed by a 2-s broadband white-noise punishment (5–20 kHz, 72 dB SPL) and a 5-s timeout. Misses and Correct Rejections received no explicit feedback.

To estimate psychometric behavior without altering the reinforcement schedule, seven low-probability unrewarded catch frequencies spanning the trained frequency range were randomly interleaved throughout training. In a subset of mice, occasional presentations at the trained frequencies were also unrewarded catch trials, accounting for approximately 5% of recorded trials.

### Behavioral analyses

Unless otherwise stated, all analyses focused on the mixed-difficulty phase, the final stage of training, after mice had extensive experience with both the easy and hard discriminations.

Discrimination performance was quantified using signal detection theory as *d*^′^ = *z*(*Hit rate*) − *z*(*False Alarm rate*), with Hit and False Alarm rates computed using the standard log-linear correction. Catch trials were excluded from d’ calculations. Easy and Hard discrimination sensitivity during the mixed-difficulty phase was calculated separately from the corresponding standard Go and No-Go frequencies and compared between groups using two-sided Wilcoxon rank-sum tests.

To ensure that animals had reliably acquired at least the easy discrimination by the beginning of the mixed-difficulty phase, mice were required to reach d’>1 either during the final 1000 non-catch trials of the easy-only training phase or from the easy Go/No-Go trials within the first 1000 non-catch trials of the mixed-difficulty phase. This criterion was met by 23 of 26 wild-type mice and all 11 16p11.2 deletion mice. The main conclusions were unchanged when all trained mice were included.

#### Psychometric performance

To quantify sensitivity to current sensory evidence, we fitted a logistic generalized linear mixed-effects model predicting the mouse’s response on each trial. Responses were coded as 0 for no lick and 1 for lick, and current sensory evidence was defined as the log-transformed tone frequency, *log*_2_(*f*), centered across included trials. Group was categorical, with wild-type mice as the reference group. The model was: *action* ∼ *group* ∗ *logFrequency_c_* + (1 + *logFrequency_c_* | *mouse*). The group × log-frequency interaction tested whether sensitivity to current tone frequency differed between groups. The model was fitted with a binomial distribution, logit link and Laplace approximation. All trials from the mixed-difficulty phase were included, including catch trials.

For visualization of mouse psychometric curves (Fig. 2E,H), four-parameter logistic functions with lower and upper lapse parameters were fitted by nonlinear least squares as a function of log₂ stimulus frequency. For Fig. 2E, functions were fitted separately for each group to mouse-by-frequency mean lick probabilities; for Fig. 2H, functions were fitted separately following Hits and FAs within each group to the corresponding group-level mean lick probabilities. These descriptive fits were separate from the trial-level GLMMs used for statistical inference.

#### Outcome-driven bias

To quantify the influence of previous outcomes on subsequent behavior, we focused on current No-Go-category trials during the mixed-difficulty phase. Analyses were restricted to trials with an inter-trial interval ≤15 s and a current stimulus frequency >10.5 kHz. We compared current licking following a Hit (a rewarded lick) with licking following a False Alarm (a punished lick) on the preceding trial. Because both conditions followed the same preceding action—a lick—this comparison quantified outcome-dependent response persistence while holding the preceding action constant. Catch/probe trials were included when their frequency was >10.5 kHz.

For each mouse, licking probability was calculated separately for each current frequency following Hits and False Alarms. Frequency × previous-outcome cells with fewer than nine trials were excluded. Licking probabilities were then averaged across eligible frequencies, weighting each frequency equally rather than according to its number of trials. Outcome-driven bias was defined as *P*(lick_t_|Hit_t–1_) − *P*(lick_t_|FA_t–1_). Outcome-driven bias was compared between groups using an independent-samples t-test and a two-sided Wilcoxon rank-sum test, and effect size was quantified using Cohen’s d.

To test outcome bias at the trial level while accounting for current stimulus frequency, we fitted a logistic generalized linear mixed-effects model predicting current licking. Previous outcome was coded as 1 following a Hit and 0 following a False Alarm, genotype as 0 for wild-type and 1 for deletion mice, and current log_2_-transformed stimulus frequency was centered across included trials. The model was: *action* ∼*group* ∗ *previousOutcome* + *group* ∗ *logFrequency_c_* + (1 + *previousOutcome* + *logFrequency_c_*| *mouse*).

The group × previous-outcome interaction tested whether outcome-dependent modulation of subsequent licking differed between groups. The model was fitted with a binomial distribution, logit link and Laplace approximation.

#### Response repetition

To characterize the tendency to repeat the preceding response while holding the preceding stimulus category constant, we compared current licking following a False Alarm (preceding lick) with licking following a Correct Rejection (preceding no-lick). Both conditions followed a No-Go stimulus, but differed in the preceding response and associated feedback. Analyses were restricted to mixed-difficulty trials, including catch/probe frequencies, with inter-trial intervals ≤15 s. As in the outcome-driven bias analysis, licking probability was calculated separately for each mouse, current frequency and preceding state. Frequency × preceding-state cells with fewer than nine trials were excluded, after which licking probabilities were averaged across frequencies, weighting each frequency equally. Response bias was defined as *P*(lick_t_ | FA_t–1_) − *P*(lick_t_ | CR_t–1_) and compared between groups using a two-sided Wilcoxon rank-sum test.

#### Modulation of outcome bias by current sensory evidence

To test whether outcome bias varied with the strength of current sensory evidence, we analyzed the same eligible current No-Go-category trials as in the primary outcome analysis. Distance above the Go/No-Go category boundary was defined as *log*_2_(*f*/10), where f is the current stimulus frequency and 10 is the category boundary in kHz. Larger values therefore indicated stronger sensory evidence for withholding a lick. We fitted a logistic GLMM predicting current licking from group, previous outcome, distance from the category boundary and their interactions. Previous outcome was coded as 1 following a Hit and 0 following a False Alarm. The model was: *action* ∼ *group* ∗ *previousOutcome* ∗ *NoGoDistance* + (1 + *previousOutcome* + *NoGoDistance* | *mouse*). The genotype × previous-outcome × distance interaction tested whether the modulation of outcome dependence by current sensory evidence differed between groups. The model was fitted with a binomial distribution, logit link and Laplace approximation.

For logistic GLMMs, β denotes the estimated fixed-effect regression coefficient on the log-odds scale; positive coefficients indicate an increase and negative coefficients a decrease in the log-odds of licking as the predictor increases or relative to the reference category.

### Experimental Design and Statistical Analysis

In the human experiment, we compared outcome-driven bias between 71 neurotypical and 53 autistic adults. A subset of 31 neurotypical and 26 autistic participants also performed the task without explicit feedback, allowing us to compare feedback conditions within participants. In the mouse experiment, we compared 23 wild-type littermates and 11 16p11.2 deletion mice that met the learning criterion. Experimenters were blind to genotype during training. In both experiments, we compared outcome bias between groups at the level of the individual participant or mouse and used trial-level mixed-effects models to account for repeated observations within individuals. The statistical tests and model specifications are described alongside each analysis above.

## Use of large language models

ChatGPT and Codex (OpenAI) were used to assist with code development and review, evaluation of analytical approaches, and manuscript editing. All analytical decisions, interpretation of results and scientific conclusions were made and verified by the authors.

## Supplementary Information

### Humans

#### 1. General response repetition in humans

To determine whether the enhanced outcome-dependent bias in autistic participants reflected a nonspecific tendency to repeat responses, we quantified the overall probability of repeating the previous response irrespective of its outcome. Raw response repetition remained close to the neutral 0.5 level in both controls (0.500±0.007 SE; Wilcoxon signed-rank, p=0.969) and autistic participants (0.491±0.009; p=0.470), with no significant difference between groups (Wilcoxon rank-sum, p=0.560; Fig. S1). Thus, the greater outcome-dependent bias in autism cannot be attributed to greater general response repetition.

In addition, information on reported ADHD diagnosis was available for all 124 participants (controls: 11 ADHD, 60 no ADHD; autistic participants: 27 ADHD, 26 no ADHD). Overall response repetition did not differ between participants who did and did not report an ADHD diagnosis (49.70% vs. 49.60%; Wilcoxon rank-sum, p=0.544), and ADHD did not significantly moderate the group difference in response repetition (Group × ADHD interaction, p=0.536).

**Figure S1:**
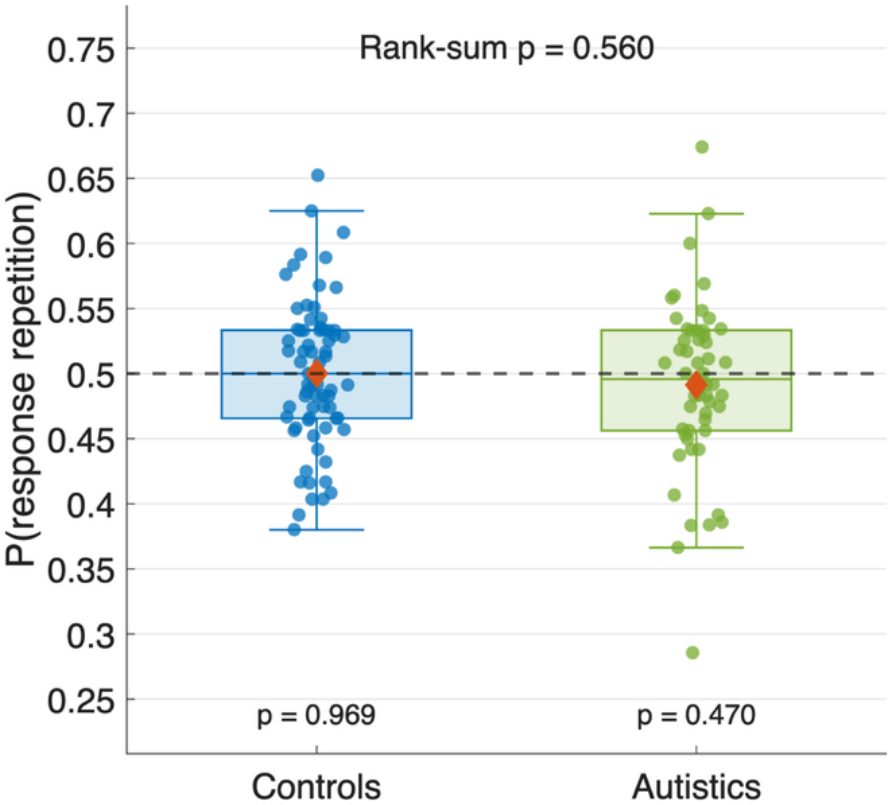
General response repetition in the human two-tone discrimination task. Overall probability of repeating the previous response for controls (blue; N=71) and autistic participants (green; N=53), irrespective of the outcome of the previous trial. The dashed horizontal line indicates the neutral repetition probability of 0.5. Neither group differed significantly from 0.5 (controls: Wilcoxon signed-rank, p=0.969; autistic participants: p=0.470), and overall repetition did not differ significantly between groups (Wilcoxon rank-sum, p=0.560).

#### 2. Outcome-driven bias validations

**Figure S2:**
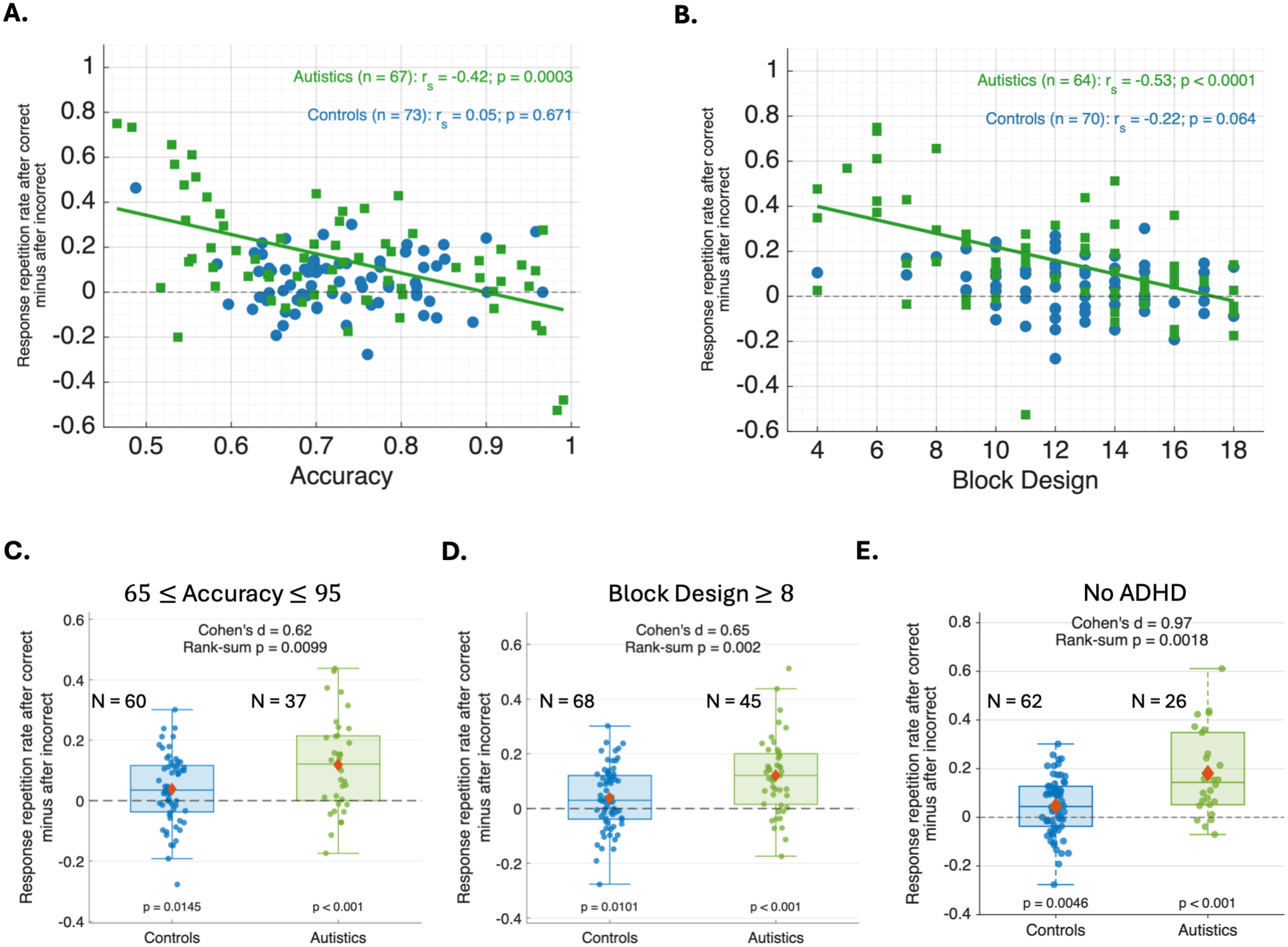
Robustness of the group difference in outcome-driven bias. A,B, Relationship between participant-level outcome-driven bias and overall task accuracy (**A**) or Block Design score (**B**) in neurotypical controls (blue dots) and autistic participants (green squares). To assess associations across a broader range of performance, these analyses were performed before application of the primary accuracy inclusion criterion; participants without an available Block Design score were omitted from B. Outcome-driven bias was defined as the difference between the probability of repeating the previous response following a correct trial and following an incorrect trial. Associations were assessed separately within each group using two-sided Spearman correlations; correlation coefficients and associated P values are indicated. Solid lines show descriptive linear fits for significant correlations. **C–E**, Robustness of the group difference in outcome-driven bias when the analysis was restricted to participants with accuracy between 65% and 95% (C), Block Design scores ≥8 (D), or participants who did not report an ADHD diagnosis (E). Points represent individual participants; box center lines indicate medians, boxes span the interquartile range, whiskers extend to the most extreme non-outlying observations within 1.5× the interquartile range, and red diamonds indicate group means. Dashed horizontal lines indicate zero outcome-driven bias. Between-group differences were assessed using two-sided Wilcoxon rank-sum tests, with Cohen’s d and P values indicated above each panel; two-sided Wilcoxon signed-rank P values against zero are shown below each group.

#### 3. Outcome history modulates performance even when trials are easy

We further asked whether persistent outcome dependence was associated with a performance cost when current sensory evidence was strong. We focused on trials in the upper quartile of absolute log-frequency difference (|log₂(f₂/f₁)| ≥ 0.170). Trials were classified according to whether the response tendency associated with the preceding outcome—repeating the previous response after a correct trial or switching after an incorrect trial—was congruent or incongruent with the correct response on the current trial. In neurotypical participants, accuracy was similar for congruent and incongruent trials (84.50±1.46% vs. 85.39±1.52%; Wilcoxon signed-rank p=0.468). In autistic participants, by contrast, accuracy was substantially higher when the outcome-driven tendency was congruent rather than incongruent with the current correct response (83.35±2.16% vs. 74.63±2.91%; p=0.001). This modulation differed significantly between groups (Cohen’s d=0.62, Wilcoxon rank-sum p=0.002; Supplementary Fig. S3). A trial-level logistic mixed-effects model confirmed the group-by-congruence interaction (β=0.66, 95% CI [0.26, 1.06], p=0.001). Thus, when sensory evidence was strong, the enhanced outcome dependence in autistic participants was associated with reduced accuracy specifically when the response tendency associated with the preceding outcome conflicted with the currently correct response.

**Supplementary Fig. S3:**
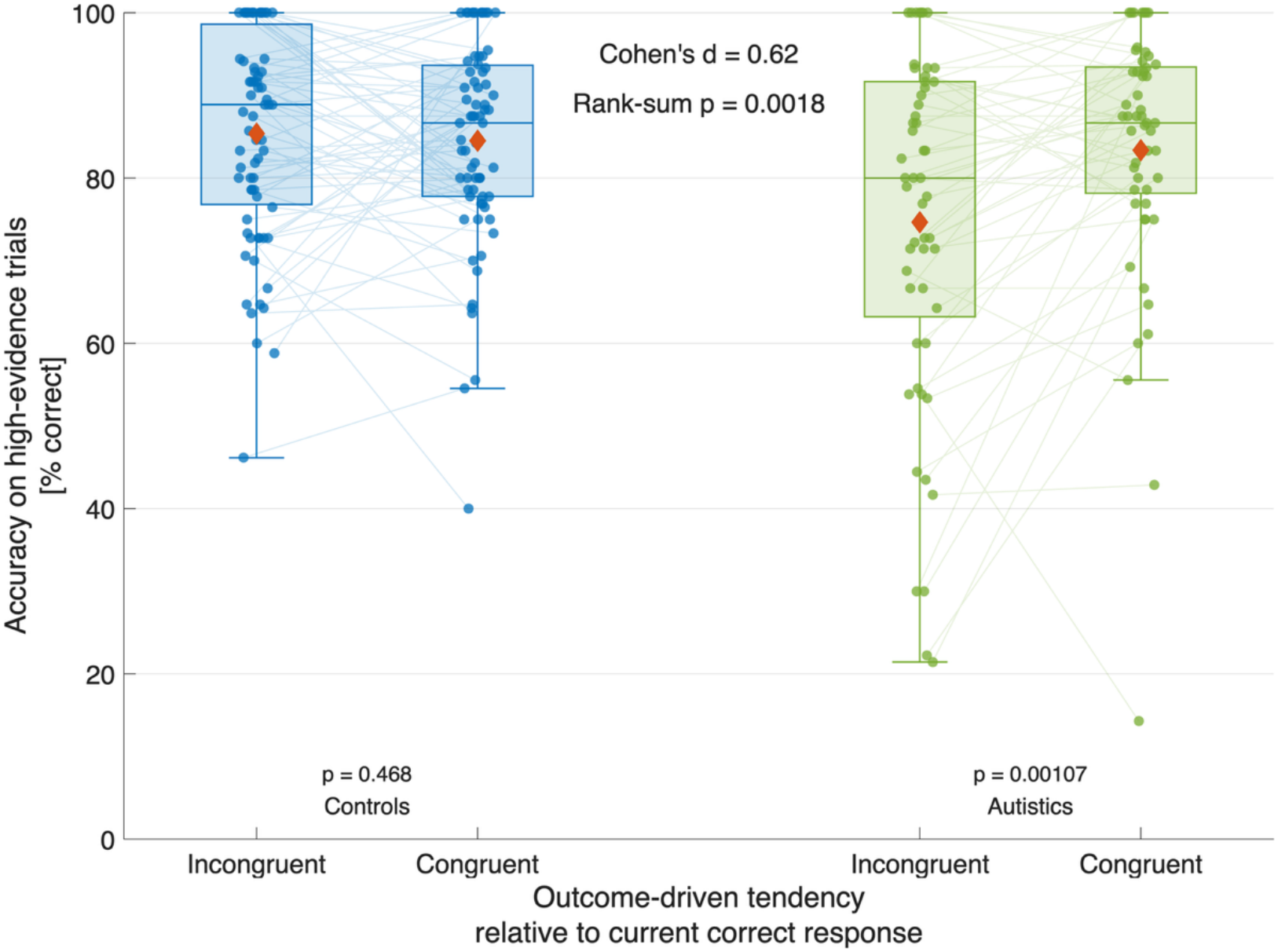
Outcome-dependent modulation of accuracy when sensory evidence is strong. Accuracy on high-evidence trials (upper quartile of |*log*_2_(*f*_2_/*f*_1_)|) was calculated according to whether the response tendency associated with the preceding outcome was congruent or incongruent with the correct response on the current trial. The outcome-driven tendency was defined as repeating the previous response following a correct trial and switching following an incorrect trial. Lines connect paired observations from individual participants; boxes show the participant distributions and red diamonds indicate group means. In neurotypical participants (blue), accuracy did not differ between congruent and incongruent trials (p=0.468), whereas autistic participants (green) were significantly more accurate when the outcome-driven tendency was congruent with the current correct response (p=0.00107). The congruence-related modulation differed significantly between groups (Wilcoxon rank-sum, p=0.0018; Cohen’s d=0.62).

#### 4. Reduced perceptual recency bias in autistic participants

We examined whether the influence of recent stimuli differed between groups. Perceptual recency was quantified for each participant as the difference in accuracy between trials in which attraction toward the preceding stimulus context facilitated the correct response (Bias+) and trials in which it impaired the correct response (Bias−; see Methods). Positive values therefore indicate an attractive influence of the preceding stimulus context on the current perceptual decision. Both groups showed a robust positive perceptual recency bias (neurotypicals: 32.4 ± 1.6%, Wilcoxon signed-rank, p < 0.001; autistics: 22.1 ± 2.3%, p < 0.001), but the bias was significantly weaker in autistic participants (Cohen’s d = 0.69; Wilcoxon rank-sum, p < 0.001; Fig. S4). A trial-level logistic mixed-effects model controlling for current sensory evidence, previous outcome and response history independently confirmed a weaker influence of the preceding stimulus context in autistic participants (group × stimulus-history interaction: β = −1.62, 95% CI [−2.36, −0.87], p < 0.001). Thus, autistic participants showed attraction toward previous stimulus context, but this influence was substantially reduced relative to neurotypical participants.

**Figure S4:**
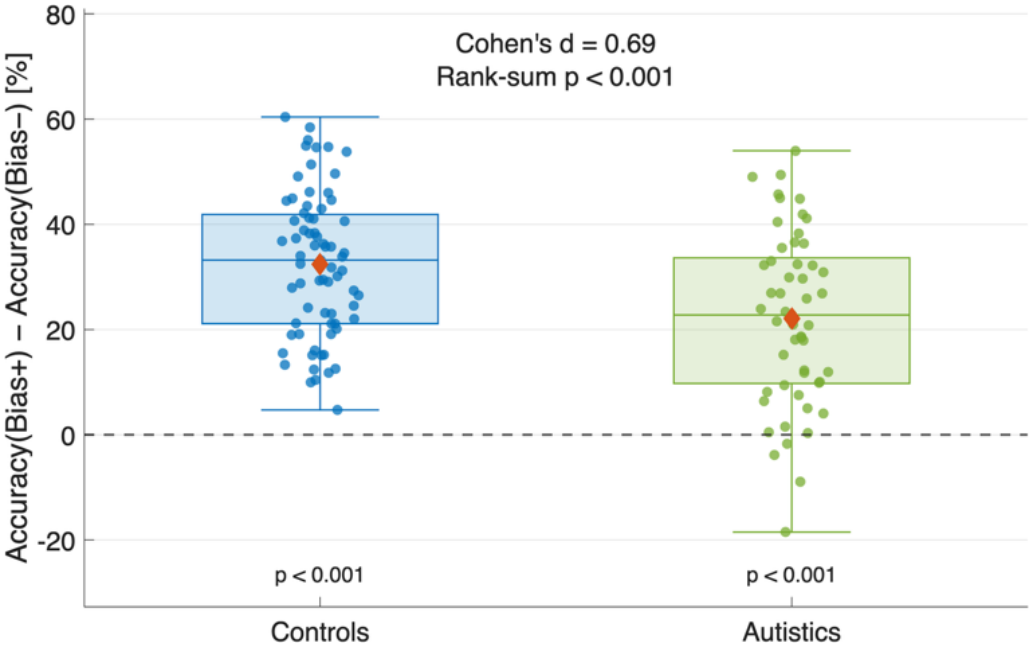
Reduced perceptual recency bias in autistic participants. Perceptual recency bias was calculated for each participant as the difference in accuracy between trials in which attraction toward the preceding stimulus context facilitated the correct response (Bias+) and trials in which it impaired the correct response (Bias−). Positive values indicate attraction toward the preceding stimulus context. Both neurotypical (N = 71, blue) and autistic participants (N = 53, green) showed a significant attractive perceptual recency bias (Wilcoxon signed-rank tests, both p < 0.001), but the bias was significantly weaker in autistic participants (neurotypicals: 32.4 ± 1.6%; autistics: 22.1 ± 2.3%; Cohen’s d = 0.69; Wilcoxon rank-sum test, p < 0.001).

#### 5. Robustness across feedback variants

Because the primary human analysis combined data acquired using a two-tone pitch discrimination task with closely related variants of explicit-feedback protocols (see Methods), we examined whether the group differences in outcome-driven bias and perceptual recency were consistent across feedback variants. Autistic participants showed greater outcome-driven bias in all three variants (informative feedback: Cohen’s d=0.45, Wilcoxon rank-sum p=0.018; salient feedback: d=0.85, p=0.002; monetary feedback: d=0.55, p=0.050; Supplementary Fig. S5 and Supplementary Table ST1). Conversely, perceptual recency was weaker in autistic participants in all three variants (informative feedback: d=−0.45, p=0.093; salient feedback: d=−0.95, p<0.001; monetary feedback: d=−0.56, p=0.020). Thus, although effect magnitudes and statistical precision varied across feedback variants, both autism-related effects showed a consistent direction across variants.

**Fig. S5:**
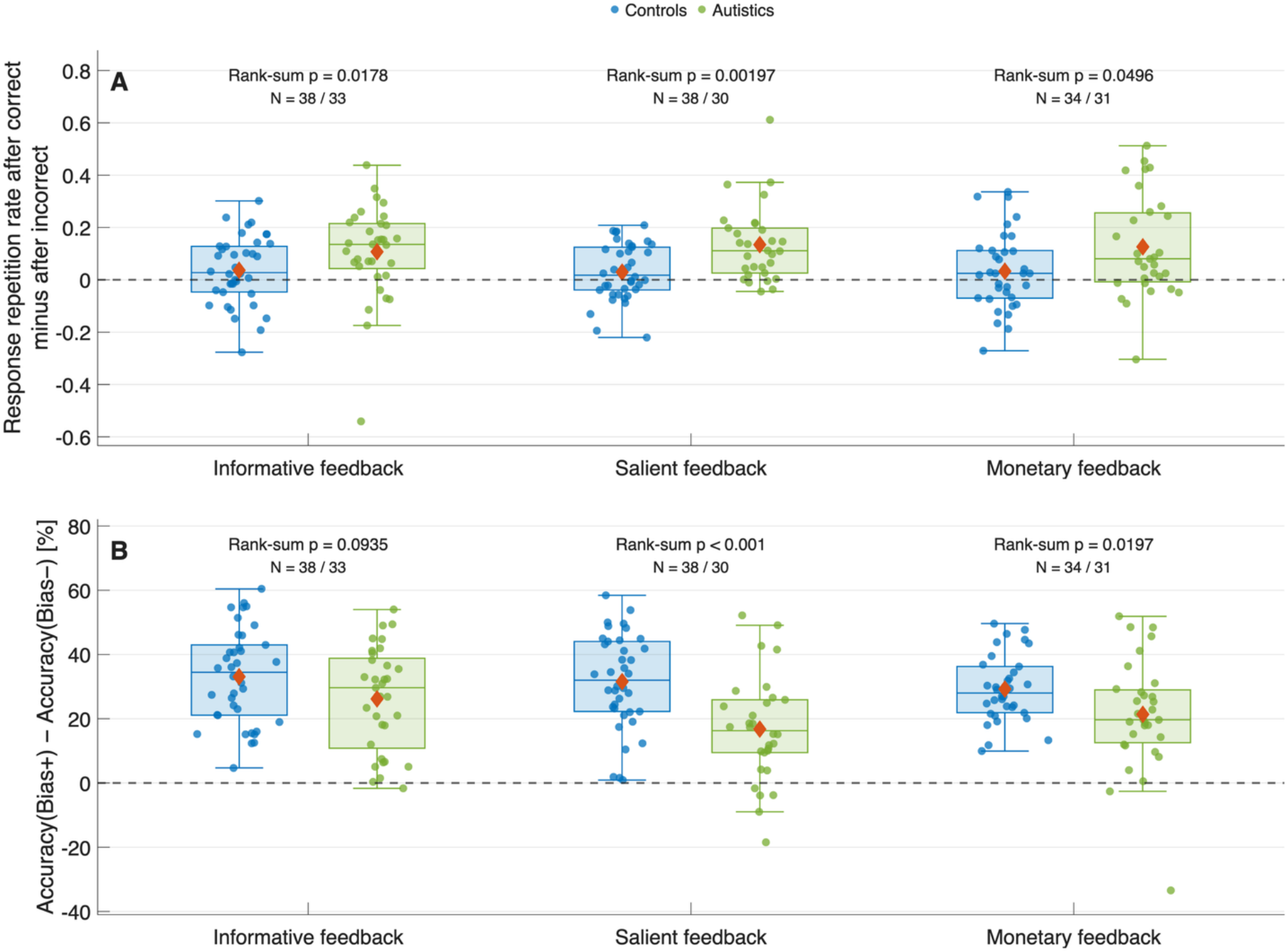
Robustness across feedback variants. **A.** Outcome-driven bias and **B.** perceptual recency in neurotypical controls (blue) and autistic participants (green), shown separately for the informative-, salient-, and monetary-feedback variants. Points represent individual participants, boxes show participant distributions, and red diamonds indicate group means. Cohen’s d and two-sided Wilcoxon rank-sum P values indicate between-group differences. Both effects showed the same direction across feedback variants: greater outcome-driven bias and reduced perceptual recency in autistic participants.

**Supplementary Table ST1:** Outcome-driven bias and perceptual recency across feedback variants.

| **Measure** | **Feedback variant** | **Neuro-typical N** | **Autistic N** | **Neurotypical mean ± SE** | **Autistic mean ± SE** | **Autistic − neurotypical** | **Cohen’s d** | **Rank-sum p** |
|---|---|---|---|---|---|---|---|---|
| Outcome bias | Informative | 38 | 33 | 0.0366 ± 0.0211 | 0.1067 ± 0.0311 | +0.0701 | 0.45 | 0.018 |
| Outcome bias | Salient | 38 | 30 | 0.0289 ± 0.0174 | 0.1347 ± 0.0262 | +0.1058 | 0.85 | 0.002 |
| Outcome bias | Monetary | 34 | 31 | 0.0326 ± 0.0252 | 0.1256 ± 0.0345 | +0.0930 | 0.55 | 0.050 |
| Perceptual recency | Informative | 38 | 33 | 33.08 ± 2.39% | 26.19 ± 2.79% | −6.88 pp | −0.45 | 0.093 |
| Perceptual recency | Salient | 38 | 30 | 31.58 ± 2.39% | 16.80 ± 3.01% | −14.78 pp | −0.95 | <0.001 |
| Perceptual recency | Monetary | 34 | 31 | 29.27 ± 1.77% | 21.37 ± 3.08% | −7.90 pp | −0.56 | 0.020 |

### Mice

#### 1. Outcome-driven bias robustness analyses

The outcome-driven bias remained robust across multiple sensitivity analyses, including alternative frequency controls, pooled-trial averaging, richer random-effects structures allowing mouse-specific frequency and outcome sensitivities, and analyses including all trained animals. The group difference did not depend on the precise sample definition or treatment of current frequencies. When all mice with valid mixed-phase outcome-history data were included, the outcome-driven bias remained larger in deletion mice (deletion: 0.236±0.050; controls: 0.076±0.027; t(35)=3.05, p=0.0044, Cohen’s d=1.10; rank-sum p=0.0021). The effect also remained when current catch/probe trials were excluded (deletion: 0.227±0.054; controls: 0.082±0.027; t(35)=2.67, p=0.011, Cohen’s d=0.96; rank-sum p=0.0055). Alternative trial-level models using a mouse-specific outcome slope, categorical frequency controls, or group-specific frequency effects produced closely similar estimates of the genotype-by-outcome interaction (*β* ≈ 0.64 − 0.69).

#### 2. Response bias

**Figure S6:**
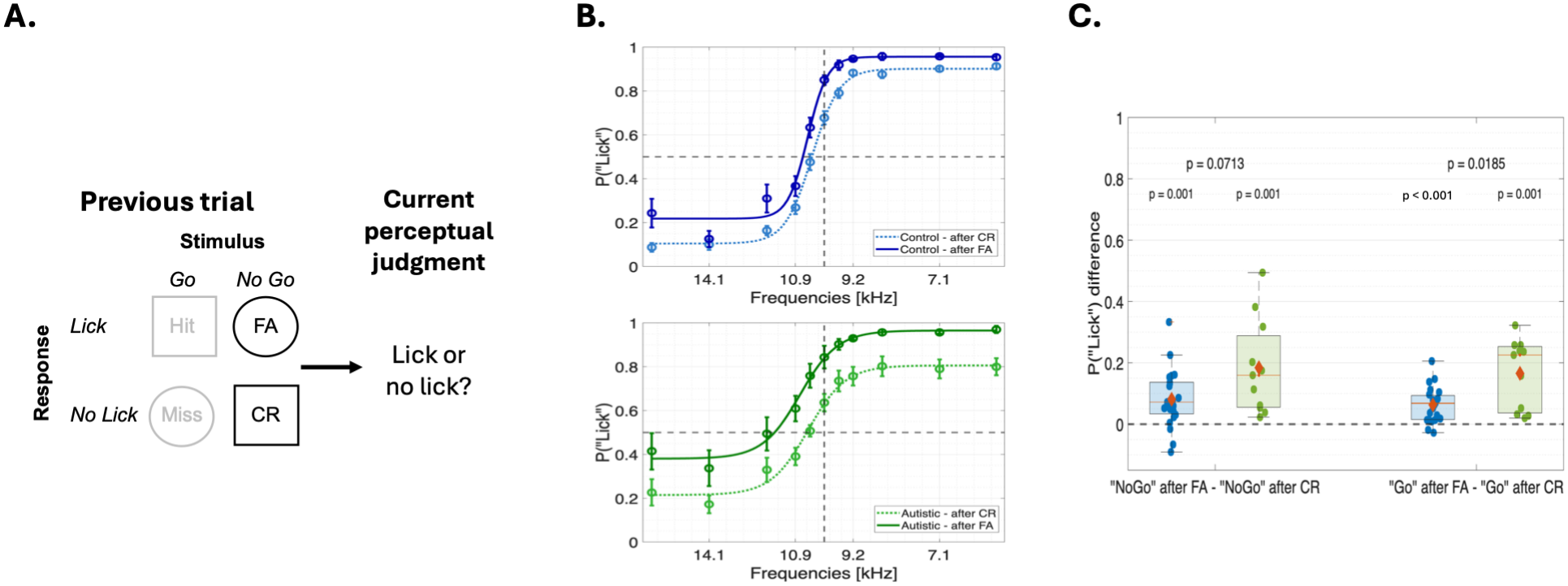
Response bias in the mouse Go/No-Go task. A. Schematic of the response-history analysis. To assess the influence of the preceding response on the current decision, we compared the probability of licking following a False Alarm (FA; previous lick) with that following a Correct Rejection (CR; previous no-lick). Because both events occurred on No-Go trials, this comparison holds the preceding stimulus category constant while differing in the preceding response. Response-history bias was defined as *P*(*lick_t_*|*FA_t_*_–1_) − *P*(*lick_t_*|*CR_t_*_–1_). **B.** Licking probability as a function of current tone frequency following an FA or CR, shown separately for wild-type controls (top) and 16p11.2 deletion mice (bottom). **C.** Response-history bias shown separately for current No-Go and Go trials. The group difference was significant on Go trials (p=0.0185) but did not reach significance on No-Go trials (p=0.0713).

#### 3. Outcome-driven bias is robust to longer-timescale response tendencies

A potential alternative explanation for the enhanced outcome bias in deletion mice is that it reflects longer-lasting fluctuations in response tendency rather than sensitivity to the immediately preceding outcome. For example, mice may fluctuate between periods of generally high and low licking, causing Hits and False Alarms to occur in different behavioral contexts. We therefore used recent licking rate as a behavioral measure of the mouse’s local response tendency and tested whether the immediate outcome effect remained after accounting for this response history.

We repeated the trial-level logistic mixed-effects analysis while additionally controlling for recent licking rate, calculated as the proportion of lick responses over the preceding 3, 5, or 10 trials. Recent licking strongly predicted current licking in all three models, indicating persistence in response tendency across trials. Nevertheless, the group × previous-outcome interaction remained similar to the primary estimate (β = 0.673) and significant for all three history windows (3 trials: β = 0.740, SE = 0.313, P = 0.018; 5 trials: β = 0.747, SE = 0.314, P = 0.017; 10 trials: β = 0.729, SE = 0.314, P = 0.020; Fig. S7). Thus, accounting for local response tendency over several timescales did not attenuate the enhanced immediate outcome dependence in deletion mice.

Recent licking rate was entered as a continuous predictor together with its interaction with group. The models otherwise retained the fixed- and random-effects structure of the primary trial-level model: action ∼ group × previousOutcome + group × recentLicking + group × logFrequency_c + (1 + previousOutcome + logFrequency_c | mouse), and were fitted with a binomial distribution, logit link and Laplace approximation.

As a complementary analysis, we accounted separately for response and outcome history at each of the preceding three trials, rather than summarizing recent response history as a single licking-rate measure. At each lag, separate indicators encoded whether the mouse had licked and whether the trial had resulted in a Hit, thereby distinguishing Hits, False Alarms, and no-lick responses. The model additionally controlled for current stimulus frequency and included mouse-specific random slopes for the immediately preceding Hit and current frequency. The immediate group × previous-outcome interaction remained significant after accounting for this trial-by-trial history (β = 0.862, SE = 0.281, P = 0.0022), providing convergent evidence that the enhanced outcome dependence was not fully accounted for by recent response history.

**Fig. S7:**
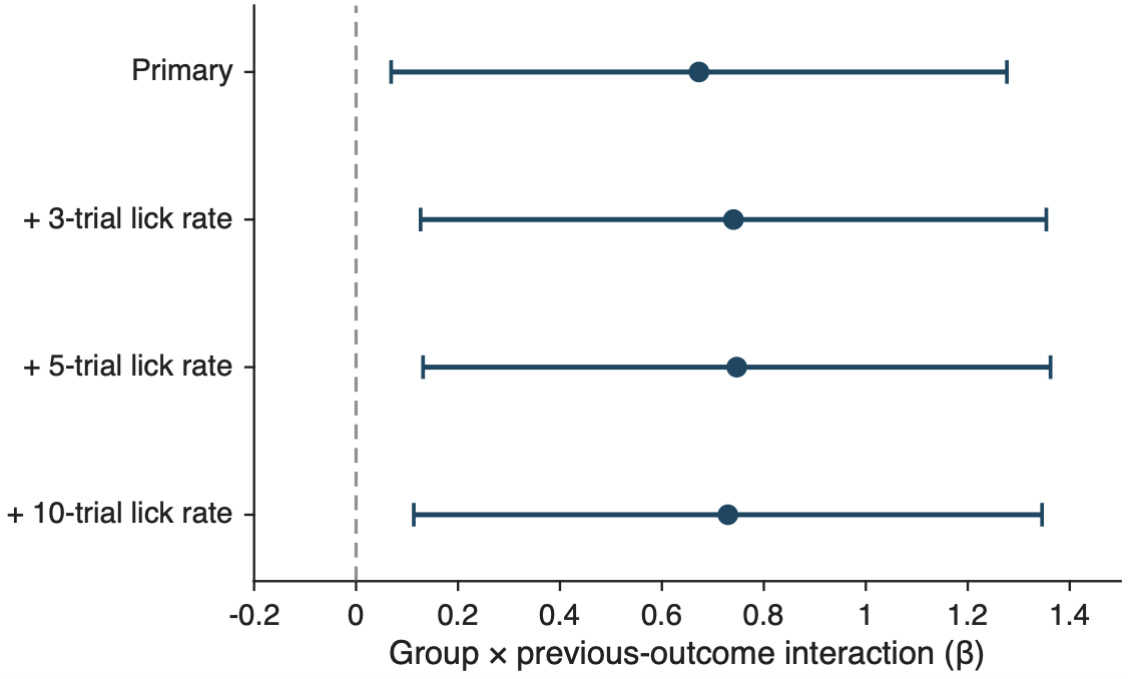
Outcome-driven bias is robust to longer-timescale response tendencies. Group × previous-outcome interaction coefficients from the primary trial-level logistic mixed-effects model and models additionally controlling for licking rate over the preceding 3, 5, or 10 trials. Recent licking rate was used as a behavioral measure of the mouse’s local response tendency. Points indicate model estimates and horizontal error bars indicate 95% confidence intervals; the dashed vertical line indicates no group × previous-outcome interaction. The enhanced outcome dependence was not attenuated after accounting for recent licking over any of the three history windows.

